# Trees of Ethiopia: A Comprehensive National Checklist Integrating Historical Floras and Modern Biodiversity Databases

**DOI:** 10.64898/2026.12.16.774255

**Authors:** Mitiku Muanenda, Ehren R. V. Moler, Victor Nsereko Wantate

## Abstract

**Background:** Ethiopia represents a critical center of plant diversity in the Horn of Africa, characterized by extreme altitudinal gradients and highly diverse ecosystems ranging from arid woodlands to Afroalpine moorlands. Despite its ecological significance, a unified, taxonomically harmonized national checklist of its tree and woody flora, integrating historical literature with modern biodiversity informatics, has remained absent.

**Methods:** We compiled a comprehensive checklist of Ethiopian woody species by digitizing the 8-volume *Flora of Ethiopia and Eritrea (FEE)* and harmonizing the taxonomy against the World Flora Online (WFO) and the World Checklist of Vascular Plants (WCVP). Occurrence data were extracted from the Global Biodiversity Information Facility (GBIF) and cross-referenced with the Botanic Gardens Conservation International (BGCI) and Kew Seed Information Database (KEW SIS). We calculated alpha and beta diversity across Ethiopia’s 14 floristic regions and mapped conservation priorities and data gaps.

**Results:** The finalized checklist comprises 1,265 species across 116 families and 470 genera, including 368 trees, 770 shrubs, and 127 lianas. The families Fabaceae and Asteraceae were the most dominant. Spatial analysis revealed that the Sidamo (SD) and Harerge (HA) floristic regions harbor the highest species richness (368 and 321 species, respectively) and the highest concentration of endemic and threatened taxa. A critical “Wallacean shortfall” was identified: 182 species (14.4%) have zero GBIF occurrence records, and only 43 species (3.4%) possess more than 200 georeferenced observations. Furthermore, a significant proportion of native species lack empirical seed storage data.

**Conclusions:** This study provides the first fully integrated, taxonomically verified national tree checklist for Ethiopia. By identifying specific floristic regions (e.g., SD, HA, BA) as conservation hotspots and highlighting severe observation and seed-banking gaps, this dataset offers a critical baseline for national restoration initiatives (e.g., the Green Legacy Initiative) and targeted *ex-situ* conservation planning. All data and interactive tools are made publicly available via the Horn of Africa Flora Hub.

## 1. Introduction

Ethiopia is recognized globally as a center of plant diversity and endemism, owing to its complex topography, wide altitudinal range, and position at the crossroads of the Afrotropical and Palearctic biogeographic realms [1,2]. The country’s vegetation spans hyper-arid *Acacia-Commiphora* woodlands, Afromontane cloud forests, and Afroalpine ecosystems [3]. Native tree and woody species form the structural backbone of these ecosystems, underpinning critical ecosystem services, supporting rural livelihoods, and playing a vital role in climate change mitigation and soil stabilization [4].

Despite this ecological importance, documenting Ethiopia’s woody flora has historically been challenging. The foundational knowledge of the country’s flora is encapsulated in the monumental 8-volume *Flora of Ethiopia and Eritrea (FEE)*, compiled over three decades [2,5]. While the FEE remains the most authoritative regional botanical reference, it is constrained by the taxonomic frameworks of its time. Recent advances in molecular phylogenetics and global taxonomic revisions have resulted in widespread nomenclatural changes, including generic splits and synonymizations that render historical texts difficult to use without modern taxonomic reconciliation [6,7].

Consequently, researchers and conservation practitioners face a fragmented data landscape. Global biodiversity databases such as the Global Biodiversity Information Facility (GBIF) and the World Flora Online (WFO) hold vast amounts of modern data, but these are often dispersed, taxonomically misaligned with regional literature, and heavily biased toward easily accessible or charismatic species [8,9]. At the national level, this fragmentation impedes the ability to accurately assess species richness, map endemism, and evaluate extinction risks across different ecological zones.

Furthermore, the “Wallacean shortfall”, the lack of comprehensive knowledge regarding the geographic distribution of species, is particularly acute in the Horn of Africa [10]. Conservation efforts, such as Ethiopia’s ambitious Green Legacy Initiative, require precise, spatially explicit, and taxonomically verified checklists to select appropriate native species for restoration. Without a unified dataset, efforts to identify which species are globally endemic, threatened, or critically lacking in seed bank representation (a “seed data gap”) are severely compromised [11].

To address these gaps, this study synthesizes historical botanical literature with modern biodiversity informatics. We digitized the FEE books, integrated occurrence records from GBIF, and harmonized taxonomy using WFO and WCVP. Our specific objectives were to: (1) generate a comprehensive, nomenclaturally validated national checklist of Ethiopian trees and woody species; (2) quantify alpha and beta diversity across the 14 floristic regions; (3) assess the spatial biases in GBIF observation records; and (4) identify priority conservation zones and species that require urgent seed banking based on IUCN threat status and global endemism. By providing this integrated dataset as a publicly accessible digital platform, we aim to facilitate evidence-based conservation and ecological research in Ethiopia.

## 2. Materials and Methods

### 2.1 Study Area

Ethiopia is located in the Horn of Africa (approx. 3°N–15°N, 33°E–48°E) and is characterized by a highly rugged topography. Elevations range from below sea level in the Danakil Depression to 4,533 m at Ras Dashen, creating a wide array of microclimates and ecosystems [1]. The country’s vegetation spans hyper-arid deserts, semi-arid *Acacia-Commiphora* woodlands, Afromontane forests, and Afroalpine moorlands.

Biogeographically, Ethiopia is divided into 14 distinct floristic regions, a classification system established by the *Flora of Ethiopia and Eritrea (FEE)* project (Figure X). These regions are defined by their unique climatic conditions, geological substrates, and distinct floristic assemblages. To ensure clarity and consistency between our spatial analyses and the historical literature, we use the standard FEE abbreviations for these regions throughout this study. The 14 floristic regions are:

- **AF**: Afar (Arid lowland)
- **BA**: Bale (Afromontane and Afroalpine)
- **EW**: Eastern (Harerge/Arsi lowlands and midlands)
- **GD**: Gondar (Northern highlands)
- **GJ**: Gojam (Northwestern highlands)
- **GG**: Gamo-Gofa (Southern Rift Valley margins)
- **HA**: Harerge (Eastern highlands and escarpments)
- **IL**: Ilubabor (Southwestern moist forests)
- **KF**: Kefa (Southwestern moist Afromontane forests)
- **SU**: Shewa Upland (Central highlands)
- **SD**: Sidamo (Southern highlands and Rift Valley)
- **TU**: Tigray Upland (Northern highlands)
- **WG**: Welega (Western highlands)
- **WU**: Welo Upland (Northeastern highlands)

This floristic framework is critical for our study, as it forms the spatial unit for our alpha diversity and conservation hotspot analyses. For reference, we note that the Sidamo (SD) and Harerge (HA) regions span extensive altitudinal gradients and represent major centers of endemism within the country [2,3].

### 2.2 Data Compilation and Taxonomic Harmonization

We compiled a comprehensive checklist of tree and woody species by integrating historical and modern data sources.

- **Historical Data:** Species records, altitudinal ranges, and ecological notes were manually digitized from the 8-volume *Flora of Ethiopia and Eritrea (FEE)*.
- **Modern Taxonomic Backbone:** Species names were standardized using the World Flora Online (WFO) and the World Checklist of Vascular Plants (WCVP). We resolved taxonomic synonyms (e.g., mapping historical *Acacia* species to modern *Vachellia* and *Senegalia* genera) to ensure nomenclatural accuracy.
- **Occurrence and Conservation Data:** We extracted georeferenced occurrence records from the Global Biodiversity Information Facility (GBIF) and cross-referenced them with the Botanic Gardens Conservation International (BGCI) Global Tree Assessment to confirm native tree status and extract IUCN Red List categories.

### 2.3 Spatial and Ecological Characterization

To characterize the ecological niches of the species, we calculated the geographic centroid (mean latitude and longitude) for each species based on verified GBIF occurrences. We extracted climatic variables (Mean Annual Temperature and Annual Precipitation) and elevation data from the ClimateAF high-resolution datasets (2.5 arc-min) using the terra package in R. Terrestrial ecoregions were assigned using spatial intersections with the WWF Terrestrial Ecoregions of the World (TEOW) shapefile.

### 2.4 Conservation Prioritization and Data Gap Analysis

We defined a “Data Gap” by cross-referencing our checklist against the Kew Seed Information Database (KEW SIS). Species lacking empirical seed storage behavior (Orthodox, Recalcitrant, etc.) were flagged. We defined a “Priority Rescue Species” as any species that is (1) Globally Endemic to the Horn of Africa (confirmed by WCVP), (2) threatened (CR, EN, VU) according to IUCN/BGCI, and (3) lacking seed storage data in KEW SIS.

### 2.5 Data Analysis and Visualization

All data manipulation and statistical analyses were performed in R (v4.6.2). Spatial data were handled using the sf package. Taxonomic diversity (families, genera, species) was summarized, and geographic distributions were mapped across the 14 floristic regions. Overlap between endemism, threat status, and seed data gaps was visualized using UpSet plots and spatial hotspot mapping.

## 3. Results

### 3.1 Taxonomic Composition and Nomenclatural Harmonization

The comprehensive national checklist of Ethiopian trees and woody species comprises 1,265 unique species belonging to 116 families and 470 genera (Table 1). Of these, 994 taxa are currently recognized as accepted names, while 95 represent historical synonyms that were resolved against the World Flora Online (WFO) backbone.

**Table 1:** Summary Statistics of the Ethiopian Woody Flora Checklist.

| Category | Metric | Count (N) | Percentage (%) |
|---|---|---|---|
| **I. Taxonomic Diversity** |  |  |  |
|  | Total Unique Species | 1,265 | 100.0 |
|  | Total Families | 116 | - |
|  | Total Genera | 470 | - |
| **II. Growth Habit** |  |  |  |
|  | Shrubs | 770 | 60.9 |
|  | Trees | 368 | 29.1 |
|  | Lianas / Climbers | 127 | 10.0 |
| **III. Nomenclatural Status** |  |  |  |
|  | Accepted Names | 994 | 78.6 |
|  | Resolved Synonyms | 95 | 7.5 |
|  | Unresolved / Other | 176 | 13.9 |
| **IV. Database Coverage** |  |  |  |
|  | GBIF (Occurrence Data) | 1,265 | 100.0 |
|  | RAINBIO (Herbarium) | 1,265 | 100.0 |
|  | WFO (Taxonomic Backbone) | 1,089 | 86.1 |
|  | WCVP (Global Checklist) | 1,074 | 84.9 |
|  | APDB (African Plants) | 1,038 | 82.1 |
|  | FEE Books (Historical) | 584 | 46.2 |
|  | BGCI (Native Trees) | 446 | 35.3 |

*(Note: Percentages are calculated based on the total of 1,265 species).*

In terms of growth forms, shrubs represent the dominant habit (770 species), followed by trees (368 species) and lianas/climbers (127 species)(Table 1). The most species-rich family was Fabaceae(202), followed by Malvaceae(107) and Asteraceae(67) (Figure 1).

**Figure 1.**
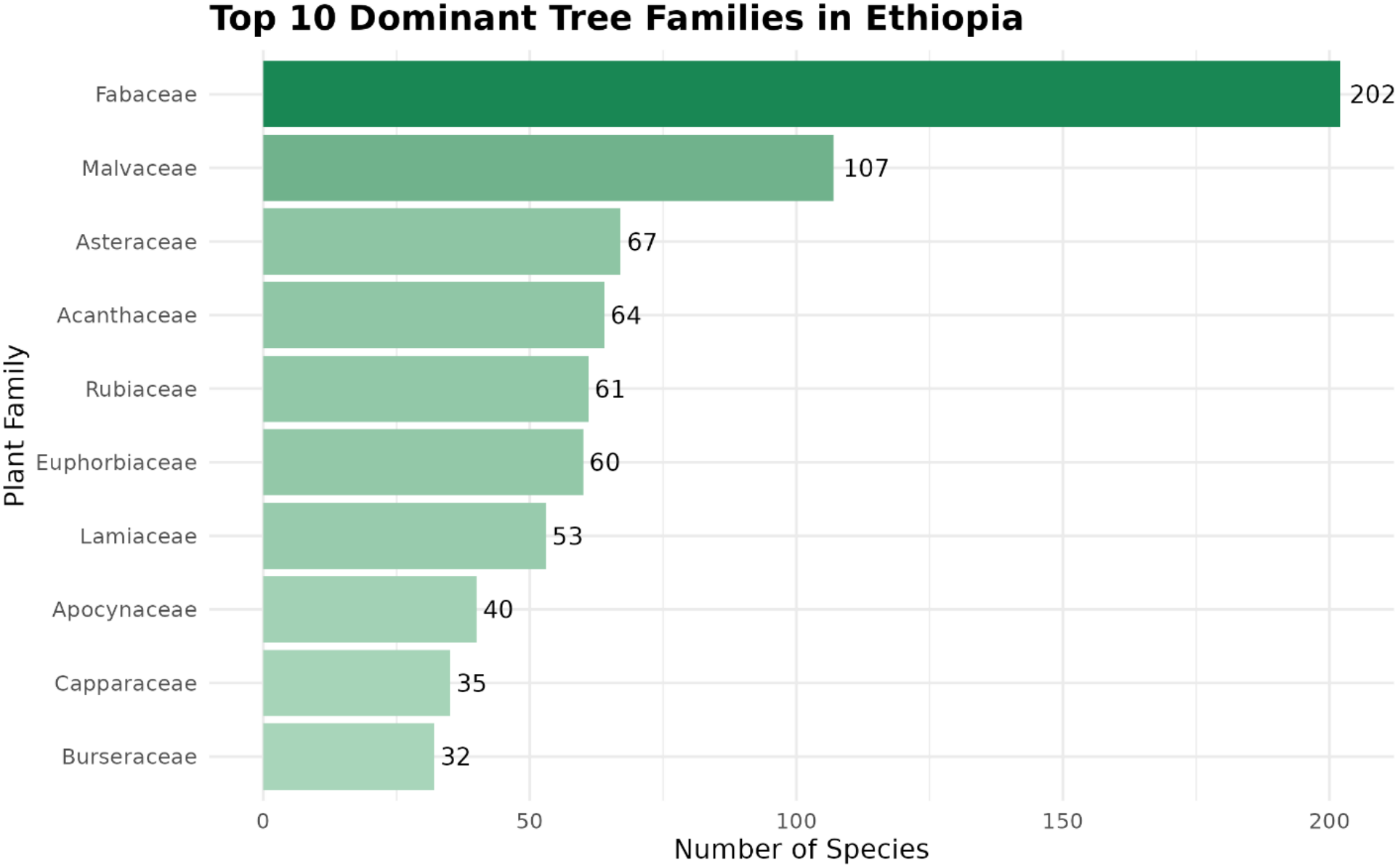
Top 10 Dominant Tree Families in Ethiopia. Bar chart illustrating the species richness of the most dominant plant families within the national checklist. The Fabaceae family represents the most species-rich lineage, followed by Malvaceae and Asteraceae. Numbers indicate the total count of unique species per family.

The integration of disparate databases demonstrated high overall validation. All 1,265 species were captured in both the GBIF and RAINBIO datasets. However, coverage varied across other platforms: 1,089 species (86.1%) matched WFO taxonomy, 1,074 (84.9%) were validated in the World Checklist of Vascular Plants (WCVP), and 1,038 (82.1%) were confirmed in the African Plant Database (APDB). Furthermore, 584 species (46.2%) had a documented historical record in the *Flora of Ethiopia and Eritrea (FEE)*, and 446 species (35.3%) were confirmed as native trees by the Botanic Gardens Conservation International (BGCI) assessment (Table 1).

### 3.2 Alpha Diversity Across Floristic Regions

Species richness varied significantly across Ethiopia’s 14 floristic regions (Figure 2; Figure 3). Sidamo (SD) was identified as the most diverse region, harboring 368 species, followed closely by Harerge (HA) with 321 species. Other highly diverse regions included Shewa Upland (SU) (243 species) and Bale (BA) (227 species). Conversely, the arid Afar (AF) region exhibited the lowest tree and woody species richness (58 species), reflecting its harsh desert and semi-desert ecological constraints.

**Figure 2.**
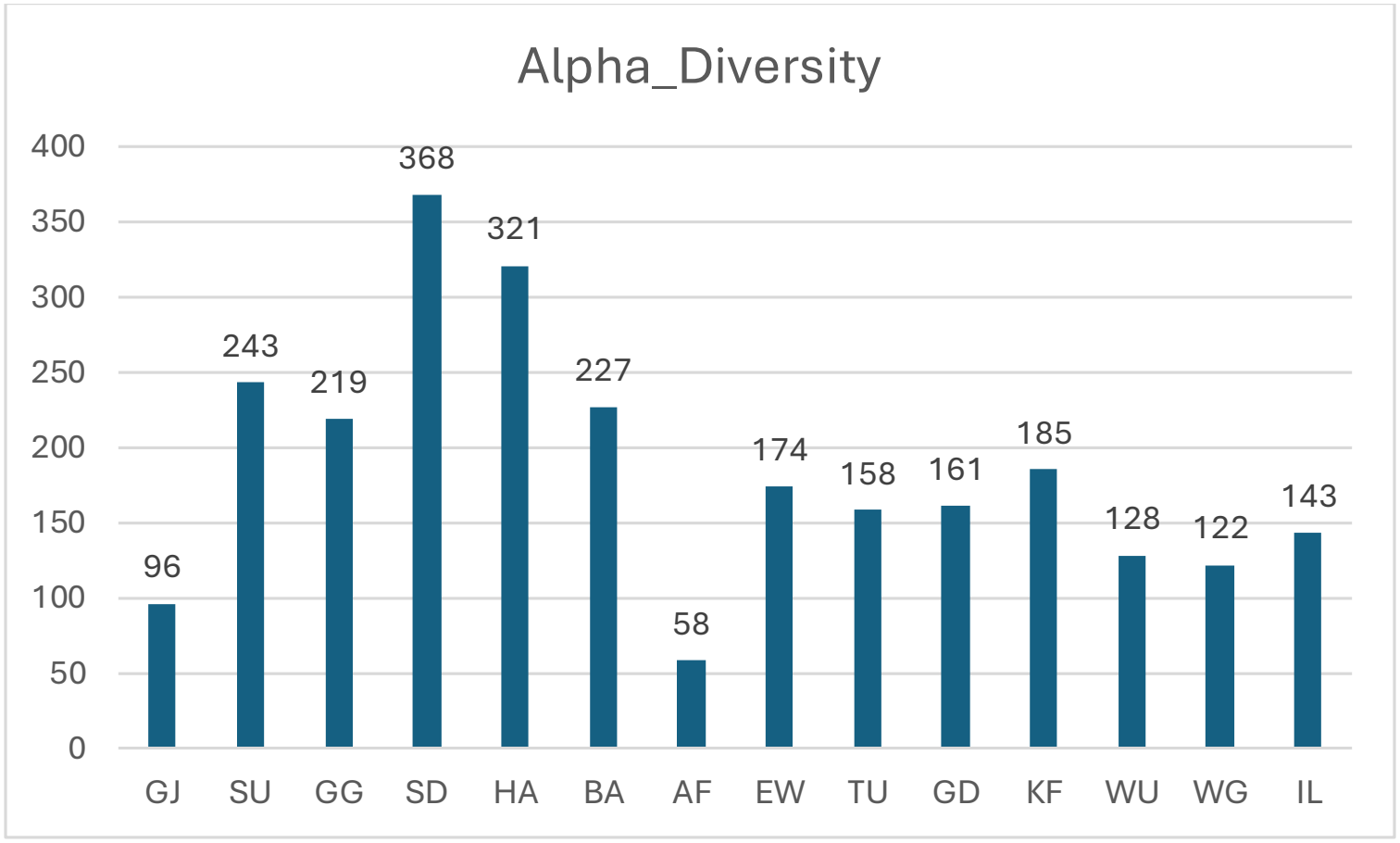
Alfa diversity tree species among the floristic regions.

**Figure 3.**
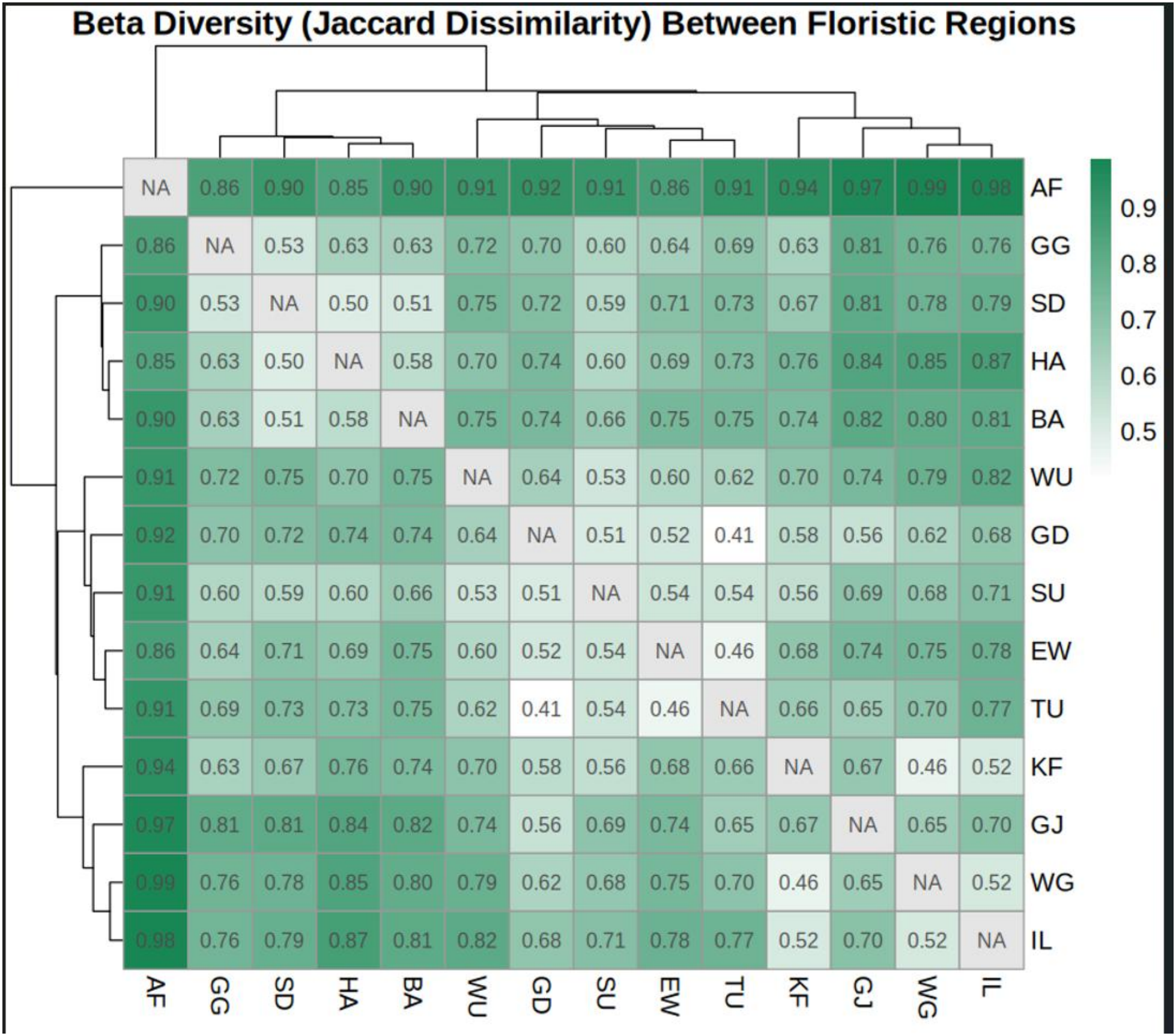
Beta Diversity (Jaccard Dissimilarity) Between Floristic Regions. Heatmap illustrating the floristic turnover and species overlap between the 14 Ethiopian floristic regions based on presence/absence data. The dendrograms (top and left) represent hierarchical clustering of regions based on similarity. Darker green colors and higher values indicate greater dissimilarity (less shared species), while lighter colors indicate higher floristic similarity.

When examining spatial patterns of endemism, Sidamo (SD) (123 species) and Harerge (HA) (108 species) again emerged as critical hotspots, containing the highest concentration of endemic taxa (Figure 5). The distribution of threatened species (IUCN categories CR, EN, VU) followed a similar spatial gradient, with the highest counts observed in SD (7 species), HA (7 species), and BA (7 species).

### 3.3 Beta Diversity and Floristic Turnover

Jaccard dissimilarity indices revealed high floristic turnover between the regions (Figure 3). The Beta diversity heatmap clustered the regions based on shared species composition. The arid Afar (AF) region showed the highest dissimilarity compared to all other regions (Jaccard distance > 0.85), reflecting its unique xerophytic flora. In contrast, the upland regions of Arsi (AR) and Bale (BA) showed the lowest dissimilarity (0.51), indicating significant overlap in their Afromontane and Afroalpine woody floras.

### 3.4 Spatial Data Gaps and the Wallacean Shortfall

An analysis of GBIF occurrence records revealed a severe spatial data gap across the Ethiopian tree flora (Figure 4). A total of 182 species (14.4%) possess zero georeferenced observations in GBIF, comprising 11 native species and 171 non-native or unclassified taxa. The majority of species (509 species; 40.2%) fall into the “11-50 observations” category. Only 43 species (3.4%) can be considered well-documented, having accumulated more than 200 georeferenced observations (Figure 5).

**Figure 4.**
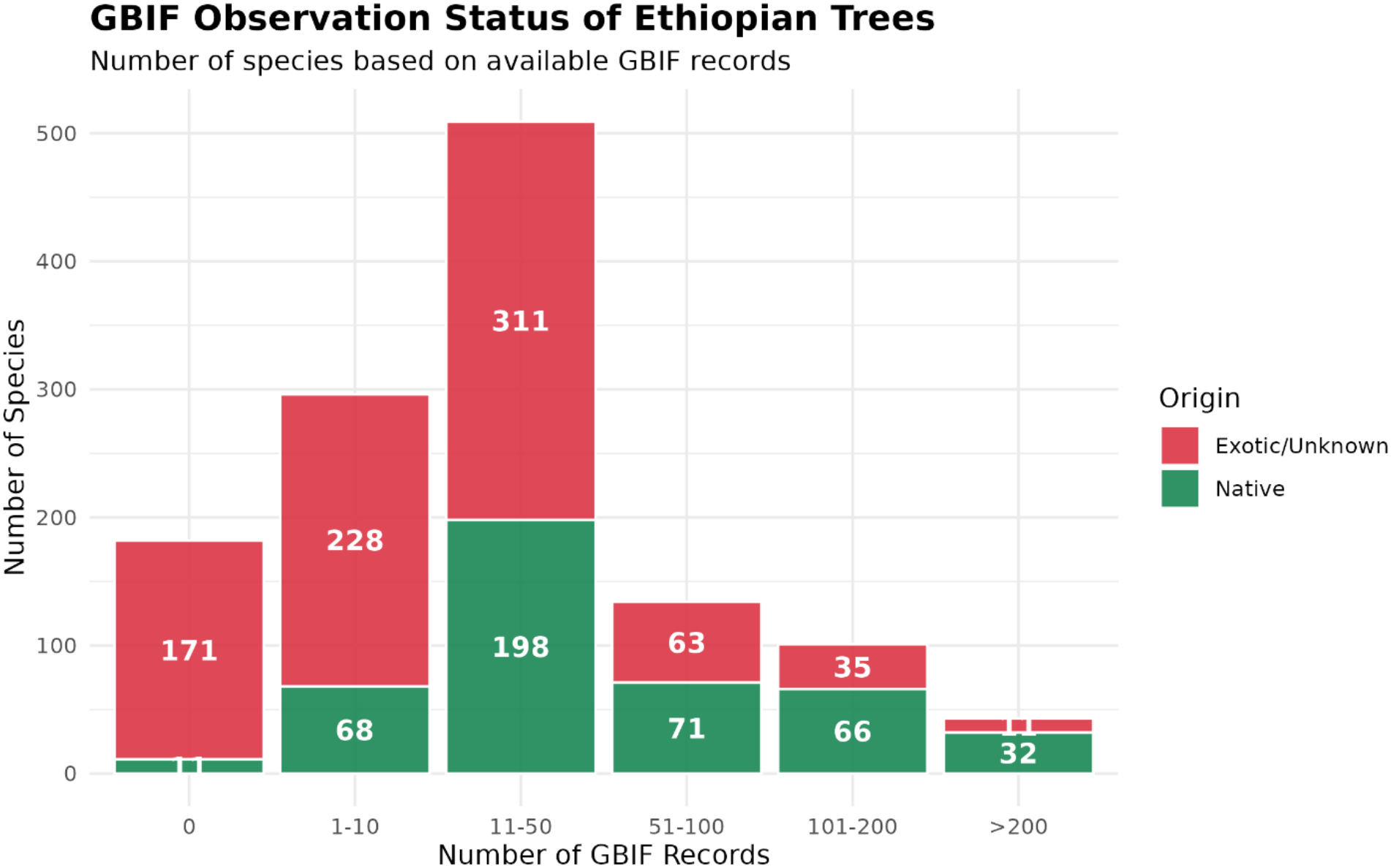
GBIF Observation Status of Ethiopian Trees. Stacked bar chart categorizing the 1,265 woody species based on the availability of georeferenced observation records in the Global Biodiversity Information Facility (GBIF). Species are grouped by observation count (0, 1-10, 11-50, 51-100, 101-200, >200) and origin (Native vs. Exotic/Unknown). The chart highlights the proportion of species facing a severe “Wallacean shortfall” (zero observations).

**Figure 5.**
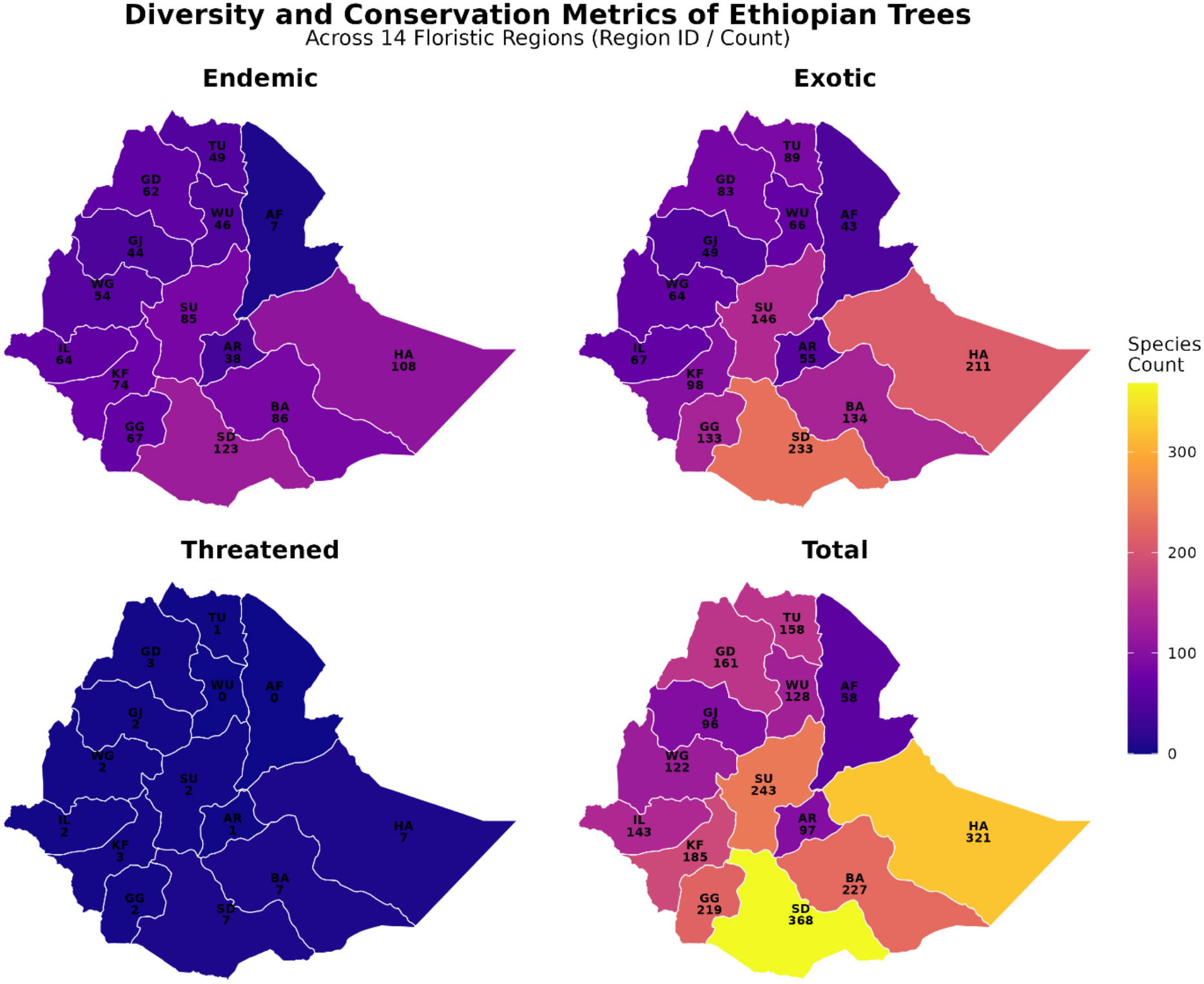
Spatial Distribution of Diversity and Conservation Metrics Across Ethiopian Floristic Regions. Multi-panel maps displaying the distribution of (A) Endemic, (B) Exotic, (C) Threatened (CR, EN, VU), and (D) Total species across the 14 floristic regions of Ethiopia. The color gradient represents the number of species, with lighter colors indicating higher diversity. Labels indicate the region abbreviation and the specific species count for that metric.

**Figure 6.**
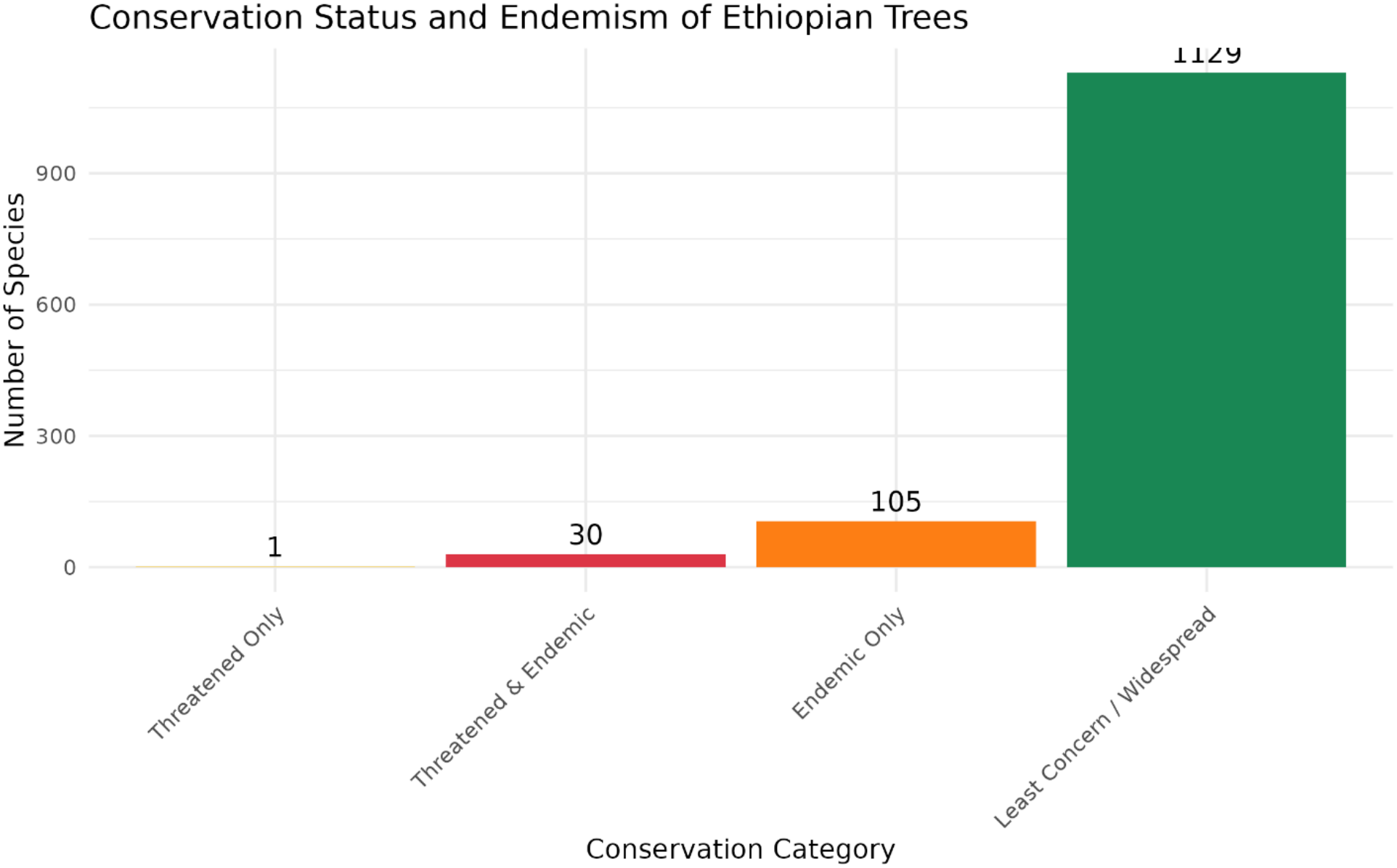
Conservation status and endemism of Ethiopian Trees(woody species).

### 3.5 Conservation and Seed Banking Priorities

The integration of global endemism (WCVP) and threat status (BGCI) with regional floristic data highlighted critical conservation priorities. The specific hotspot maps (Figure 5) visually isolate the globally endemic and threatened species. While the overall number of documented threatened species remains low (31 species identified in the FEE checklist), their spatial clustering in the SD, HA, and BA regions suggests that these areas require immediate *in-situ* protection. Furthermore, cross-referencing with the Kew Seed Information Database (KEW SIS) revealed that a significant portion of these threatened, endemic species lack empirical seed storage data, representing a critical *ex-situ* conservation gap.

## 4. Discussion

### 4.1 Taxonomic Composition and the Dominance of Fabaceae

Our comprehensive checklist identifies 1,265 woody species across 116 families, with Fabaceae, Malvaceae and Asteraceae as the most species-rich lineages. This aligns with broader patterns of plant diversity across tropical Africa, where these families often dominate both in terms of species richness and ecological significance [1,2]. The dominance of Fabaceae is particularly notable in Ethiopian dry Afromontane and woodland ecosystems, where nitrogen-fixing woody legumes (e.g., *Acacia, Vachellia, Senegalia*, and *Albizia* species) play critical roles in soil fertility and ecosystem resilience [0,2]. However, local-scale studies have sometimes reported different dominant families (e.g., Rubiaceae in specific Afromontane forests [0]), highlighting the importance of our national-scale synthesis in capturing the broader taxonomic signal that local inventories may miss.

The high proportion of shrubs (770 species) relative to trees (368 species) reflects the ecological realities of Ethiopia’s arid and semi-arid lowlands, where woody vegetation is often dominated by multi-stemmed, drought-adapted shrubs rather than tall canopy trees. This structural characteristic has direct implications for restoration planning, as shrub-dominated ecosystems may require different management and propagation strategies than forest ecosystems.

### 4.2 Spatial Patterns of Diversity: The Sidamo-Harerge Hotspot

Our spatial analysis identified Sidamo (SD) and Harerge (HA) as the most species-rich floristic regions, harboring 368 and 321 species, respectively. These regions also exhibited the highest concentrations of endemic and threatened taxa. This finding is strongly corroborated by previous biogeographical analyses of the *Flora of Ethiopia and Eritrea* (FEE) area, which identified Sidamo and Harerge as provinces with the highest figures of stenochorous (province-restricted) species and narrow endemics [1]. The FEE-based literature explicitly notes that Sidamo and Harerge contain the highest numbers of narrow endemic taxa, with the two regions together accounting for a significant proportion of Ethiopia’s endemic woody flora [1,3].

The ecological drivers of this pattern are likely multifaceted. Both regions span extensive altitudinal gradients, from arid lowlands to moist Afromontane forests, creating a mosaic of habitats that support high turnover (beta diversity) and niche partitioning. The high beta diversity observed between these regions and the rest of the country (Figure 3) suggests that they harbor unique floristic assemblages that are not replicated elsewhere. For conservation planning, this underscores the need to prioritize these regions for *in-situ* protection and to develop region-specific seed collection strategies.

### 4.3 The Wallacean Shortfall and Biases in GBIF Occurrence Data

A critical finding of this study is the severe spatial data gap: 182 species (14.4%) lack any georeferenced GBIF occurrence records. This aligns closely with global estimates for tropical trees, where approximately 15% of species have no observations and roughly 30% have fewer than ten unique presence records [2]. The high proportion of data-deficient species in our checklist highlights the persistent “Wallacean shortfall” in Ethiopian botany [2].

The observed data bias is twofold. First, there is a strong taxonomic bias: the species with zero records are disproportionately non-native or unclassified taxa, while many native, endemic species also remain undocumented. Second, there is a clear geographic bias. Previous analyses have shown that GBIF coverage for trees is particularly poor in central and northeast Africa [2], and our results confirm that even within Ethiopia, observation density is heavily skewed toward accessible, well-studied regions. This bias is not unique to Ethiopia; similar patterns have been documented in other African biodiversity databases, such as the NaijaFLO project in Nigeria, which identified similar “dark spots” limiting robust biogeographical analyses [2].

The integration of historical literature (the FEE books) with modern databases is a critical step toward closing this gap. Our dataset, which combines 584 FEE-derived records with GBIF and WFO data, provides a more complete picture than any single source alone. However, the fact that 14.4% of species still lack any modern occurrence data highlights the need for targeted digitization of herbarium specimens and field surveys in under-sampled regions.

### 4.4 Conservation Implications: From Checklists to Actionable Priorities

The conservation implications of this work are significant. Ethiopia has already made strides in plant conservation through its Red List Initiative, which has assessed 196 species as Critically Endangered and 135 as Endangered [3]. However, our analysis reveals that conservation attention must be spatially targeted: the Sidamo, Harerge, and Bale regions host the highest concentrations of threatened and endemic woody species.

A more pressing concern is the intersection of threat status and the seed banking gap. For many of the endemic and threatened species identified in our hotspot maps, there is no empirical data on seed storage behavior (Orthodox, Recalcitrant, etc.) in the Kew Seed Information Database (KEW SIS). This represents a critical *ex-situ* conservation gap. As Ethiopia scales up its Green Legacy Initiative (GLI), one of the world’s largest landscape restoration programs [5], there is a risk that a narrow suite of easily propagated (often exotic) species will dominate planting efforts [5]. To ensure that restoration efforts enhance rather than erode native biodiversity, it is imperative that the species prioritized for planting are those with known seed biology and proven ecological suitability.

Our integrated platform directly addresses this need by providing, for the first time, a single point of access for:

1. **Taxonomic validation** (WFO/WCVP).
2. **Geographic distribution** (GBIF).
3. **Conservation status** (BGCI/WCVP).
4. **Seed biology** (KEW SIS).
5. **Historical ecological context** (FEE).

This multi-layered dataset enables restoration practitioners to select species that are both ecologically appropriate and logistically feasible to propagate, thereby supporting the GLI’s goal of restoring native biodiversity [5].

### 4.5 Limitations and Future Directions

This study has several limitations. First, the manual digitization of the FEE books, while rigorous, is subject to human error and taxonomic lag. The FEE volumes were published over several decades, and taxonomic revisions have continued since their publication. We mitigated this by harmonizing all names against the WFO backbone, but some historical records may have been lost in translation. Second, the GBIF occurrence data is inherently incomplete and biased toward accessible areas, as discussed above.

Future work should focus on three priorities:

1. **Targeted field surveys** in the data-deficient regions identified here (e.g., parts of Afar and Somali regions) to fill the Wallacean shortfall.
2. **Seed collection and storage trials** for the priority species identified in our conservation matrix, particularly those with no KEW SIS records.
3. **Integration of climate change projections** to model how the suitable ranges of these species may shift under future scenarios, enabling proactive conservation planning.

### 4.6 Conclusions

This study provides the most comprehensive, taxonomically harmonized national checklist of Ethiopian woody species to date. By synthesizing historical literature with modern biodiversity databases, we have identified critical hotspots of diversity and endemism, quantified severe gaps in occurrence data and seed biology, and provided a robust, publicly accessible platform to guide conservation and restoration efforts. The dataset and tools presented here offer a foundation for evidence-based decision-making in support of Ethiopia’s ambitious restoration and conservation targets.

## Supporting information

The dataset contain the list of all species with yes(the species record in the source) no(no recorded) record for the sources used for this study

## Declarations

### Ethics approval and consent to participate

**Not applicable**.

### Consent for publication

**Not applicable**.

### Availability of data and materials

All data generated or analysed during this study are included in this published article and its early dataset can be access at; https://zenodo.org/records/14902000s. The update datasets used for this publication can by access through authors request. All extracted source records are traceable to their original repositories (World Flora Online [WFO], World Checklist of Vascular Plants [WCVP], Global Biodiversity Information Facility [GBIF], Botanic Gardens Conservation International [BGCI], and the Kew Seed Information Database [SID]) and primary empirical literature. The integrated Horn of Africa flora database is also accessible via the project portal (https://flora-ethiopia.wehenet.com/hornflora/, since currently under development and the access only opposable by login by asking authors).

## Competing interests

The authors declare that they have no competing interests.

## Funding

This research received no specific grant from any funding agency in the public, commercial, or not-for-profit sectors.

## Authors’ contributions

MM conceptualized the study, designed the methodology, performed the systematic literature search, extracted and analysed the data, and wrote the original draft of the manuscript. ERVM and VNW contributed to data interpretation, ecological and physiological synthesis, and critically reviewed and edited the manuscript. All authors read and approved the final manuscript.

## Acknowledgements

The authors gratefully acknowledge the global and regional botanical repositories and research communities including Flora project Of Ethiopia and Erirtea(FEE) which produce 8 volume books of the countries which are historical record sources of this study, World Flora Online (WFO), World Checklist of Vascular Plants (WCVP), Global Biodiversity Information Facility (GBIF), Botanic Gardens Conservation International (BGCI), and the Royal Botanic Gardens, Kew Seed Information Database (SID), whose open-access records made this synthesis possible.

## Notes

https://flora-ethiopia.wehenet.com/hornflora/

### Competing Interest Statement

The authors have declared no competing interest.

